# Visual degradation shapes the temporal dynamics of audiovisual word matching: An ERP and decoding study

**DOI:** 10.64898/2026.12.17.774449

**Authors:** Ying Xin, Qiyao An, Fengyu Cong, Wenbo Luo, Guanghui Zhang

## Abstract

Audiovisual word matching requires perceptual identification of written words and evaluation of their relationship to speech, yet how visual degradation influences these processes over time remains unclear. We used event-related potentials (ERPs) and multivariate pattern analysis (MVPA) to examine visual blur and semantic congruency in an audiovisual word-matching task. Twenty-seven adults (12 males; 21.6 ± 1.98 years old) judged whether spoken and written Chinese words matched in meaning, with written words presented at four Gaussian blur levels (SD = 0, 25, 36, and 50). The behavioral results revealed that increasing blur reduced accuracy and slowed responses, with significant interactions between blur and congruency in both measures. ERP analyses revealed significant main effects of blur level on N170 and P2 amplitudes, with clear words eliciting a more negative N170 and a more positive P2 than blurred words. N400 and late positive potential (LPP) amplitudes showed significant main effects of both factors and interactions between them. Four-class decoding distinguished blur levels from approximately 106 to 800 ms in both matching and mismatching conditions. Pairwise decoding distinguished clear from blurred words from approximately 106–127 ms, while slight versus moderate blur first exceeded chance around 269 ms. Above-chance congruency decoding extended from approximately 392, 453, and 616 ms to 800 ms for clear, slightly blurred, and moderately blurred words, respectively. Under severe blur, no such interval was detected within 800 ms. Consistent with the bimodal interactive activation model, these findings suggest that visual degradation affects early processing of written input and constrains its subsequent comparison with spoken words.

## 1. Introduction

In everyday life, spoken and written words frequently provide corresponding information that must be evaluated together. For example, a traveler listening to an announcement may need to identify the named destination on a distant or blurred electronic display. Determining whether the spoken and written words refer to the same concept is important for effective communication and goal-directed behavior, particularly when visual information is difficult to identify. Classic demonstrations of audiovisual speech interactions establish that information from different senses can influence perception (Mcgurk & Macdonald, 1976), and neuroimaging work has identified interactions between written symbols and speech sounds (Van Atteveldt et al., 2004). More generally, reliability-based accounts of multisensory integration propose that the relative contributions of sensory cues depend on their precision (Alais & Burr, 2004; Ernst & Banks, 2002). These accounts were developed largely from perceptual estimation tasks and should not be assumed to explain lexical-semantic judgments directly. Nevertheless, how reduced visual reliability influences the neural processes underlying semantic matching between presented spoken and written words remains poorly understood.

Event-related potentials (ERPs) offer a way to examine how perceptual and semantic processing unfold over time. Early perceptual processing is sensitive to the quality and difficulty of visual word recognition. Previous ERP studies have shown that reduced word legibility, perceptual integrity, and increased visual crowding can modulate neural activity in the N170 latency range (Civera et al., 2024; Vergara-Martínez et al., 2021; G. Zhang et al., 2025). In addition, early ERP responses during visual word recognition have been associated with orthographic and lexical processing, with recent evidence suggesting that the P200 may also be sensitive to semantic information and task demands (Duan & Tong, 2024; Lee et al., 2022; Yang et al., 2026). Studies of audiovisual speech perception have further demonstrated that visual stimulus reliability can influence early auditory responses, particularly the P2, suggesting that cross-modal information can affect neural processing before later semantic-related responses emerge (Shatzer et al., 2018; Shen et al., 2020). However, these findings have primarily been obtained from unimodal visual word recognition or audiovisual speech perception. It remains unclear whether degrading written words modulates early neural responses when spoken and written words are presented, and how such early perceptual effects relate to subsequent audiovisual semantic matching.

At later processing stages, the N400 is a well-established neural response associated with meaning-related processing and is sensitive to semantic expectancy and contextual relationships (Kutas & Federmeier, 2011; Kutas & Hillyard, 1980). Previous studies have further demonstrated that visual stimulus quality can interact with semantic context during word recognition, as reflected in N400 modulations (Xiong et al., 2024; Y. Zhang et al., 2022). Cross-modal ERP studies have also shown that semantic relationships between spoken and written words can influence meaning-related neural responses across auditory and visual modalities (Holcomb & Anderson, 1993; Li & Huang, 2021). Beyond the N400, the Late Positive Potential (LPP) is a sustained positive-going ERP response that has been extensively investigated in relation to attentional allocation and stimulus significance (Fields, 2023; Hajcak et al., 2010; MacNamara et al., 2022; G. Zhang et al., 2025). Recent theoretical work has also highlighted potential links between the LPP, contextual updating, and memory-related processing, although its precise functional significance remains debated (Fields, 2023). Importantly, much of the evidence concerning the LPP comes from emotional or motivationally salient stimuli (Wu et al., 2026), and its interpretation in audiovisual semantic matching remains less established. It therefore remains unclear whether systematically degrading written words affects early perceptual processing, later semantic congruency-related activity, or both when spoken and written words are presented. Examining the N400 and LPP alongside earlier ERP responses may provide complementary information about how visual degradation influences the temporal dynamics of audiovisual semantic matching.

Beyond conventional ERP analyses, time-resolved multivariate pattern analysis (MVPA or decoding) provides a complementary approach for investigating the temporal dynamics of neural information processing. Whereas ERP analyses typically quantify voltage differences at selected electrodes and time windows, MVPA exploits spatial patterns of activity across multiple EEG channels to determine when neural information distinguishing experimental conditions becomes detectable (Grootswagers et al., 2017). Importantly, by separately decoding perceptual and semantic dimensions, MVPA can help characterize their relative temporal dynamics and examine whether perceptual information becomes decodable before semantic information. For example, Zhang et al. (2025) combined ERP and MVPA analyses in a color-word Stroop task and found that perceptual integrity could be decoded from approximately 150–600 ms, whereas color-word congruency became reliably decodable later, from approximately 360–800 ms, providing evidence for distinct temporal profiles of perceptual and congruency-related processing. More broadly, multivariate EEG analyses have been applied to spoken-word recognition, lexico-semantic processing, and audiovisual matching, demonstrating their utility for tracking neural information associated with linguistic and cross-modal relationships (Alsius et al., 2016; McMurray et al., 2022; Petit et al., 2024; Wang & Kuperberg, 2024; Xin, Xu, et al., 2026). However, previous studies have generally examined perceptual and semantic processing in unimodal tasks or audiovisual matching without systematically manipulating visual stimulus quality. Consequently, it remains unclear whether increasing the degradation of written words delays the emergence or reduces the strength of neural information distinguishing semantically matching from mismatching spoken and written words.

### 1.1 Aims of the present study

The present study aimed to investigate how visual degradation influences the behavioral and neural dynamics of audiovisual semantic matching. Spoken words and written words were presented, with the visual words displayed at four levels of degradation. Participants judged whether the auditory and visual stimuli matched semantically. We combined behavioral measures, conventional ERP analyses, and time-resolved decoding to examine how visual degradation influences perceptual processing, and semantic matching. We hypothesized that increasing visual degradation would affect behavioral accuracy and reaction times, as well as early perceptual ERP components, including the N170 and P2. We further predicted that visual degradation would modulate audiovisual semantic matching effects during later processing stages, as reflected in the N400 and LPP. Finally, we expected time-resolved MVPA to reveal distinct temporal profiles for visual degradation and semantic congruency. Specifically, we examined whether the magnitude of differences in visual degradation influenced the onset of above-chance decoding within matching and mismatching conditions, and whether increasing visual degradation altered the onset and duration of above-chance decoding between matching and mismatching trials.

## 2. Method

### 2.1 Participants

Twenty-eight healthy students from Liaoning Normal University (12 males; 18–30 years old, mean age = 21.6 ± 1.98 years) participated in the experiment. One participant was excluded due to a mean behavioral accuracy below 60%, resulting in a final sample of 27 participants for the EEG all EEG analyses. All participants were right-handed, had normal or corrected-to-normal vision, and reported normal hearing, and had no history of neurological or psychiatric disorders. Written informed consent was obtained from all participants before the formal experiment. The study was approved by the Institutional Review Board of Liaoning Normal University (No.: LL2026387) and conducted in accordance with the Declaration of Helsinki.

### 2.2 Material

The experiment was programmed and conducted in MATLAB R2022a. Visual stimuli were presented by Psychtoolbox (Version 3.0.19). Fifty-two semantics of object were selected based on the previous studies (Krautz & Keuleers, 2022; Snodgrass & Vanderwart, 1980), excluding some objects which have more than one usual Chinese name and obvious writing features. Half of stimuli were natural objects and the other were artificial. All of these words are two Chinese characters and presented in black SimHei font (250 pt) on white square background with 1500*1500 pixel.

A behavioral experiment with 30 participants was conducted prior to the EEG recording, employing 12 levels of image blur to characterize recognition performance; four blur levels (0, 25, 36, 50) were ultimately selected for the EEG paradigm based on staged changes in accuracy and reaction time across low, moderate, and high blur ranges, with full behavioral details provided in the supplementary materials. All pictures were operated to 4 blur level by Gaussian blur function imgaussfilt(), using standard deviation as a measurement.

Auditory materials were generated using the Ondoku text-to-speech system (https://ondoku3.com/zh-hans/), with two synthetic male voices and two synthetic female voices. Each stimulus lasted approximately 550 ms, and all stimuli were matched for perceived loudness, and subjected to identical processing procedures. The audio files were saved in mono WAV format with a sample rate of 24 kHz and a bit depth of 32-bits.

Auditory stimuli were presented through CANYON-G6 over-ear headphones, whereas visual stimuli were displayed on a 23.8-inch Lenovo LED screen (1920 × 1080 pixels, 60 Hz refresh rate). The viewing distance was maintained at approximately 57 cm, corresponding to a visual angle of approximately 13.8° for each visual stimulus.

### 2.3 Procedure

On each trial, a visual word was presented at the center of the screen at one of four Gaussian blur levels (SD = 0, 25, 36, or 50), with a spoken word that was either semantically congruent or incongruent with the visual word (see Figure 1). Participants were instructed to put respond using their hands on a standard QWERTY keyboard, with their left and right index finger resting on the “F” key and the right index finger on the “J” keys, respectively. For half of the participants, the “F” key was assigned to matching stimuli and the “J” key to mismatching stimuli. For the remaining participants, the response mapping was reversed. Words with four levels of vagueness were presented with equal probability (1:1:1:1), as were matching and mismatching trials. Each of eight conditions was presented in 52 trials. In total, 416 trials were included in the experiment. Each visual word was presented once at each blur level under the congruent condition and once at each blur level under the incongruent condition. Before the formal experiment, participants completed a practice session consisting of 20 trials to familiarize themselves with the task.

**Fig. 1.**
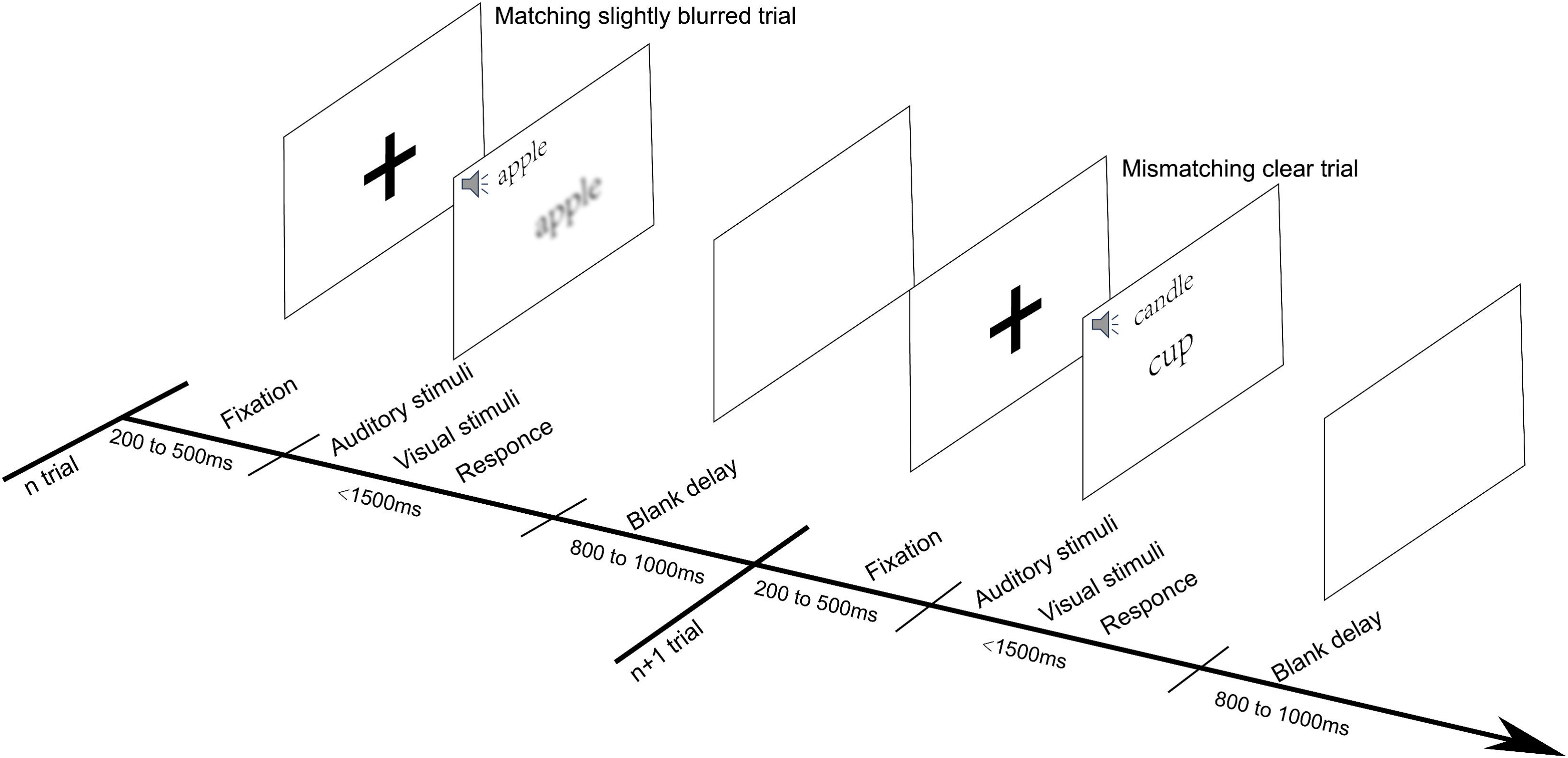
Experimental procedure and examples of stimuli. Each trial began with a fixation cross presented for 200–500 ms, followed by an auditory stimulus (duration ∼550 ms). The visual stimulus appeared 150 ms after auditory onset and remained on screen until a response was made or for a maximum of 1500 ms. A blank screen with a jittered duration of 800–1000 ms ended each trial. Participants were asked to judge whether the spoken and written words matched in meaning within 1500 ms. The upper examples show a matching slightly blurred trial and a mismatching clear trial, respectively.

Each trial began with a fixation cross (jittered 200–500 ms). The auditory stimulus (duration: ∼550 ms) was then presented first, followed 150 ms later by the onset of the visual stimulus (Chen & Spence, 2011; Marslen-Wilson, 1987). Thus, the auditory stimulus preceded the visual by 150 ms and continued for approximately 400 ms after visual onset, creating a temporal overlap between the two modalities. The visual stimulus remained on screen until a response was made or for a maximum of 1500 ms, thereby outlasting the auditory offset. Participants were instructed to judge semantic congruency as quickly and accurately as possible within the 1500 ms response window. A blank screen (jittered 800–1000 ms) ended each trial.

### 2.4 EEG recording and processing

EEG signals were recorded at a sampling rate of 1000 Hz with a NeuroScan SynAmps amplifier (SynAmps2TM Mode 8050, NeuroScan). The 64-channel electrode montage followed the international 10–20 system and included FPz/1/2, AF3/4, Fz/1/2/3/4/5/6/7/8/11/12, FT11/12, FCz/1/2/3/4/5/6/, T7/8, TP7/8, C1/2/3/4/5/6, CPz/1/2/3/4/5/6, M1/2, Pz/1/2/3/4/5/6/7/8, POz/3/4/7/8, and Oz/1/2 electrodes. Electrooculographic (EOG) activity was recorded using electrodes placed at the outer canthi of both eyes and below the left eye. Electrode impedances were maintained below 5 kΩ throughout the recording.

Offline EEG preprocessing was performed in MATLAB 2024a using the EEGLAB V2023a (Delorme & Makeig, 2004) and ERPLAB V13.0 (Lopez-Calderon & Luck, 2014) toolboxes. Continuous EEG data were re-referenced to the average of the left and right mastoids (M1, M2). A 48–52 Hz notch filter was applied to attenuate 50 Hz line noise, followed by a noncausal Butterworth band-pass filtere (0.1 - 30 Hz, 48 dB/octave roll-off) (G. Zhang, Garrett, & Luck, 2024a, 2024b). Ocular artifacts associated with blinks and eye movement were corrected using an optimized independent component analysis consistent with earlier works (Dimigen, 2020; Luck, 2022; G. Zhang, Garrett, Simmons, et al., 2024; G. Zhang et al., 2025). Bad channels were interpolated using ERPLAB’s spherical spline method. The continuous data were then segmented into epochs extending from 200 ms before to 800 ms after stimulus onset. Each epoch was baseline-corrected by subtracting the mean voltage during the 200-ms prestimulus interval. Trials with incorrect behavioral responses or voltages exceeding the ±200 μV threshold in any channel were excluded from further analyses. As a result, a mean 80.67 % of total trials for each condition was being retained for further analysis.

### 2.5 Behavior data analysis

We conducted a 2-way repeteated measures analysis of variance (rmANOVA) to behavioral data [i.e., reaction time (RT), accuracy], with matching (matching vs. mismatching) and blurred degree (0,25,36,50) as within-subject factors. Besides, we calculated inverse efficiency scores (IES) for each participant and condition by dividing mean reaction time (RT) by the proportion of correct responses (i.e., behavioral accuracy), yielding IES = RT/accuracy (G. Zhang et al., 2025). Higher IES values indicate lower processing efficiency, as this metric integrates both speed and accuracy into a single index.

We used Greenhouse-Geisser corrections and simple effect analysis with the Bonferroni correction if necessary. Partial eta squared (*η_p_*^2^) was used as indices of effect size.

### 2.6 ERP analysis

We selected the time windows and electrode sites for each ERP component based on prior studies (Fan et al., 2015; Hu et al., 2012; Lau et al., 2008; Olofsson et al., 2008) and visual inspection of the grand-average waveforms and scalp topographies in the present study. We quantified each component using mean amplitude because it is less sensitive to background noise than peak amplitude (Clayson et al., 2013; G. Zhang & Luck, 2023). We measured N170 from 150 to 200 ms at PO7, PO8, P7 and P8, and P2 from 180 to 260 ms at Fz, F1, F2, FCz, FC1 and FC2. We measured N400 from 400 to 500 ms at CPz, CP1, CP2, Pz, P1 and P2, and LPP from 500 to 700 ms at CPz, CP1, CP2, Cz, C1 and C2 electrodes.

For each ERP component, we analyzed mean amplitude using a separate 4 × 2 rmANOVA with visual blur level (Gaussian SD = 0, 25, 36, or 50) and semantic congruency (congruent or incongruent) as within-subject factors. Greenhouse–Geisser corrections were applied, and simple effect analysis with Bonferroni correction were performed where appropriate. We reported effect size as partial eta squared (*η_p_*^2^).

### 2.7 Correlation between behavior data and ERP

Pearson correlation analyses were used to examine whether mean amplitude of each ERP components was associated with reaction times (RTs) and behavioral accuracy across all experimental conditions and participants. False Discovery Rate (FDR) correction was applied to adjust the correlation p-values across all ERP components.

### 2.8 SVM-based decoding analysis

We conducted three independent decoding analyses. First, we decoded semantic congruency (matching vs. mismatching trials) separately at each of the four visual blur levels (Gaussian SD = 0, 25, 36, and 50). Second, we used four-way classification to decode blur level separately for matching and mismatching trials. Third, to assess sensitivity to finer differences in blur, we performed binary decoding for each of the six possible pairs of blur levels. We tested each pair separately within the matching and mismatching conditions.

Before decoding, we downsampled the EEG data to 50 Hz (see Zhang, Wang, Xin, et al., 2026, for an evaluation of downsampling in ERP decoding) (G. Zhang, Wang, Xin, et al., 2026). For each of the three decoding analyses, we trained a separate classifier for each participant at each time point, using the voltages across 60 EEG channels as features (Han et al., 2026). We used MATLAB’s fitcsvm() function to train binary support vector machine (SVM) classifiers and fitcecoc() to train four-class models composed of binary SVM classifiers. We set the SVM regularization parameter to its default value (BoxConstraint = 1), consistent with previous findings for EEG decoding (Xin, Hou, et al., 2026; G. Zhang, Carrasco, et al., 2024). We used predict() function to obtain class labels for the held-out test data and calculated decoding accuracy as the proportion of predictions that matched the true labels.

To estimate decoding performance on held-out data with a limited number of trials, we used three-fold cross-validation within each participant, following prior ERP decoding work (G. Zhang, Wang, Winsler, et al., 2026). For each participant, we randomly partitioned the trials in each stimulus condition into three nonoverlapping subsets and averaged the trials within each subset to form one pseudotrial. We trained the classifier on two pseudotrials per condition and tested it on the third, rotating the held-out subset so that each pseudotrial served as test data once. We repeated this procedure 100 times with new random trial assignments and averaged decoding accuracy across folds and repetitions to reduce variability due to any single partition.

### 2.9 Statistical analysis for decoding performance

We tested decoding accuracy against the theoretical chance level for each classification task. Chance was 50% for both binary analyses (matching vs. mismatching at each blur level and pairwise comparisons of blur levels within each congruency condition) and 25% for four-way blur classification within each congruency condition.

For each decoding time course, we used a cluster-based permutation test to assess whether accuracy exceeded chance while controlling for multiple comparisons over time. At each poststimulus time point, we performed a one-tailed, one-sample t test across participants against the corresponding chance level. We grouped consecutive time points that met the cluster-forming threshold of p < .05 and summed the t values within each cluster to obtain its cluster mass. We then evaluated each cluster mass against the permutation-derived null distribution, using a family-wise error rate of .05 for each time course.

## 3. Result

### 3.1 Behavioral results

For behavioral accuracy (see Fig. 2a), statistical analysis results showed a significant main effect for blur level (F(3,78) = 608.943, *p* < 0.001, *η*_p_^2^ = 0.959), with lower accuracy at higher blur level. The main effect for semantic congruency was also significant (F(1,26) = 18.356, *p* < 0.001, *η_p_*^2^ = 0.414). Participants responded more accurately on mismatching trials than on matching trials. The interaction between blur level and semantic congruency was significant statistically (F(3,78) = 21.931, *p* < 0.001, *η_p_*^2^ = 0.458), indicating that the accuracy difference between matching and mismatching trials varied with blur level. The simple effect of blur level was significant on both matching trials (F(3,78) = 61.343, *p* < 0.001, *η_p_*^2^ = 0.885) and mismatching trials (F(3,78) = 23.113, *p* < 0.001, *η_p_*^2^ = 0.743). Only at level 50 (F(1,78) = 24.795, *p* < 0.001, *η_p_*^2^ = 0.488), the comparison of matching and mismatching trials was significant, no significant comparison at level 0 (F(1,78) = 0.634, *p* = 0.433, *η_p_*^2^ = 0.024), 25 (F(1,78) = 0.795, *p* = 0.381, *η_p_*^2^ = 0.030), 36(F(1,78) = 3.376, *p* = 0.078, *η_p_*^2^ = 0.115).

**Fig. 2.**
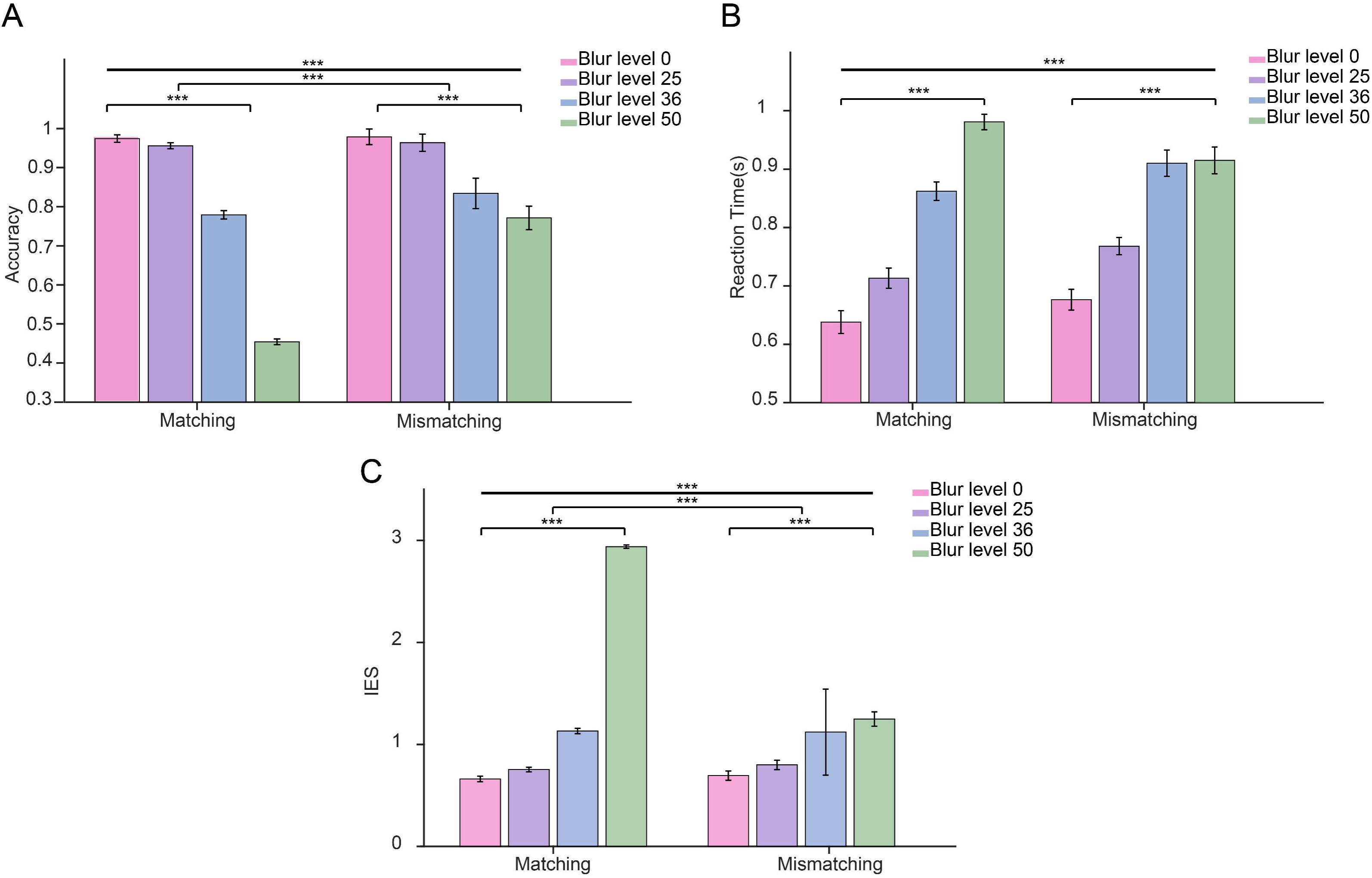
Bar charts of behavioral accuracy (A), reaction time (B), and the inverse efficiency score (IES) between reaction time and accuracy (C) as a function of blur level (0, 25, 36, 50) and semantic congruency (matching vs. mismatching). Error bars represent standard errors of the mean.

Reaction time (see Fig. 2b) revealed a main effect for blur level (F(3,78) = 286.959, *p* < 0.001, *η_p_*^2^ = 0.917). Although mean RTs were longer on matching trials than on mismatching trials, the main effect of semantic congruency was not significant (F(1,26) =2.188, *p* < 0.151, *η_p_*^2^ = 0.078). The interaction between blur level and semantic congruency was significant (F(3,78) =29.277, *p* < 0.001, *η_p_*^2^ = 0.530). The simple effect of blur level was significant on both matching trials (F(3,78) = 247.402, *p* < 0.001, *η_p_*^2^ = 0.969) and mismatching trials (F(3,78) = 78.315, *p* < 0.001, *η_p_*^2^ = 0.907). All pairwise comparisons between blur levels were significant except 36 versus 50 on mismatching trials (*p* = 0.718). The congruency effect was significant at blur level 0 (F(1,78) = 16.097, *p* < 0.001, *η_p_*^2^ = 0.382), blur level 25 (F(1,78) =23.664, *p* < 0.001, *η_p_*^2^ = 0.476), blue level 36 (F(1,78) = 10.916, *p* = 0.003, *η_p_*^2^ = 0.296) and blur level 50 (F(1,78) = 7.847, *p* = 0.009, *η_p_*^2^ = 0.232).

Inverse efficiency scores (IES; Fig. 2c) showed significant main effects of blur level (F(3,78) = 51.370, *p* < 0.001, *η_p_*^2^ = 0.664) and semantic congruency (F(1,26) = 10.215, *p* = 0.004, *η_p_*^2^ = 0.282) were both significant. The interaction was also significant (F(3,78) = 14.839, *p* < 0.001, *η_p_*^2^ = 0.363). Simple effect analysis result showed that IES varied across the four blur levels on both matching trials (F(3,78) = 74.198, *p* < 0.001, *η_p_*^2^ = 0.903) and mismatching trials (F(3,78) = 63.735, *p* < 0.001, *η_p_*^2^ = 0.888).

Comparisons of matching and mismatching trials at each blur level showed significant differences at blur levels 0 (F(1,78) = 8.038, *p* = 0.009, *η_p_*^2^ = 0.236), 25 (F(1,78) = 6.331, *p* = 0.018, *η_p_*^2^ = 0.196), and 50 (F(1,78) = 13.633, *p* = 0.001, *η_p_*^2^ = 0.344). The difference at blur level 36 was not significant (F(1,78) = 0.042, *p* = 0.840, *η_p_*^2^ = 0.002).

### 3.2 Conventional ERP analyses and correlations between ERP amplitudes and behavioral performance

Fig.3 showed that mean N170 amplitude varied significantly across blur levels (F(3,78) = 6.412, *p* = 0.001, *η_p_*^2^ = 0.198). Neither the main effect of semantic congruency (F(1,26) = 1.554, *p* = 0.224, *η_p_*^2^ = 0.056) nor the interaction effect (F(3,78) = 0.179, *p* = 0.910, *η_p_*^2^ = 0.007) was significant. Additionally, N170 amplitude showed no significant correlation with either RT (r = 0.048, *p* = 0.481), or with accuracy (r = 0.024, *p* = 0.721).

**Fig. 3.**
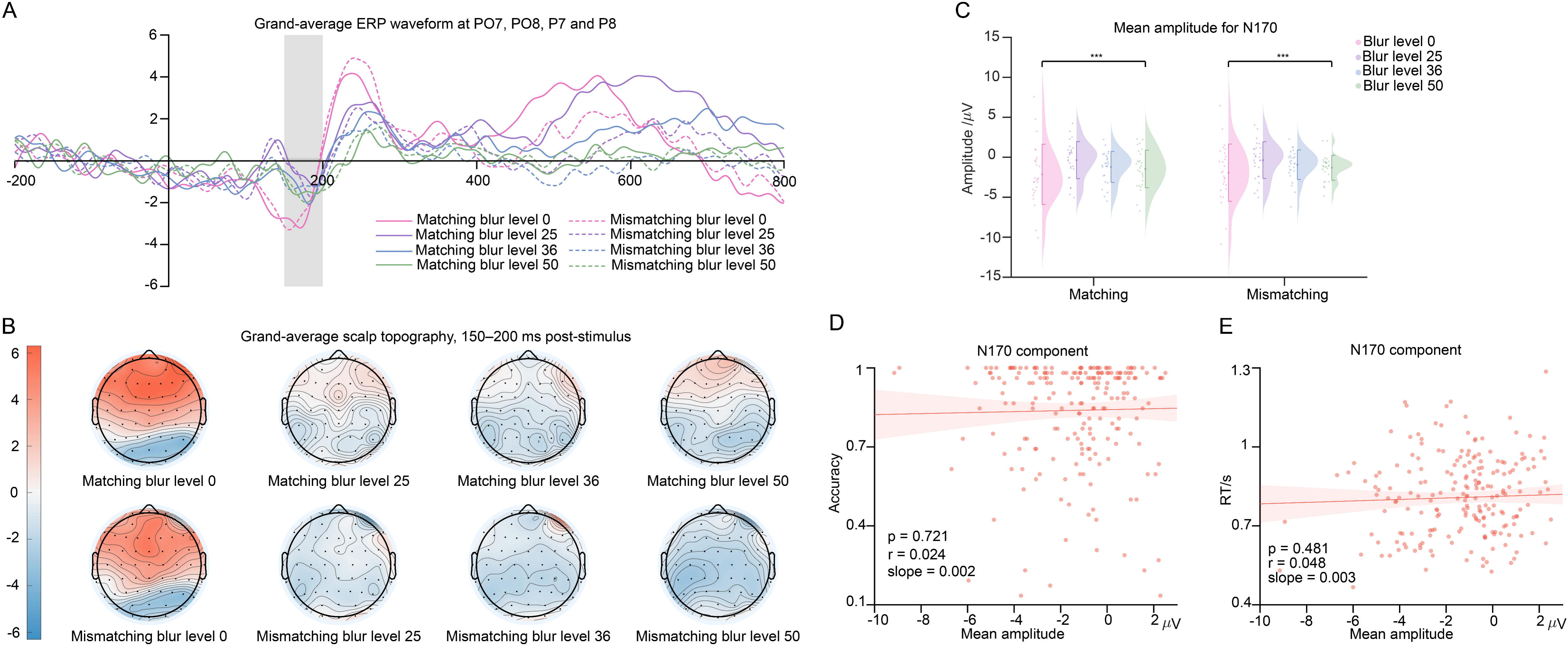
(A) Grand average waveforms of the N170 at PO7, PO8, P7, and P8 electrode sites for each condition; the grey shadow area marks the 150–200 ms time window. (B) Grand average topographic maps in the 150–200 ms time window for each condition. (C) Mean amplitudes of the N170 for individuals for each condition (quantified from 150 to 200 ms). (D) and (E) Correlation between mean amplitude of the N170 and behavioral accuracy/reaction time, respectively. Each circle represents a single participant.

Fig.4 showed mean P2 component, varied significantly across blur levels (F(3,78) = 51.348, *p* < 0.001, *η_p_*^2^ = 0.664). Neither the main effect of semantic congruency (F(1,26) = 0.491, *p* = 0.490, *η_p_*^2^ = 0.019) nor interaction effect (F(3,78) = 2.412, *p* = 0.073, *η_p_*^2^ = 0.085) was significant. The P2 amplitudes were significantly correlated with both RT (r = 0.219, *p* = 0.001) and behavioral accuracy (r = 0.237, *p* < 0.001).

**Fig. 4.**
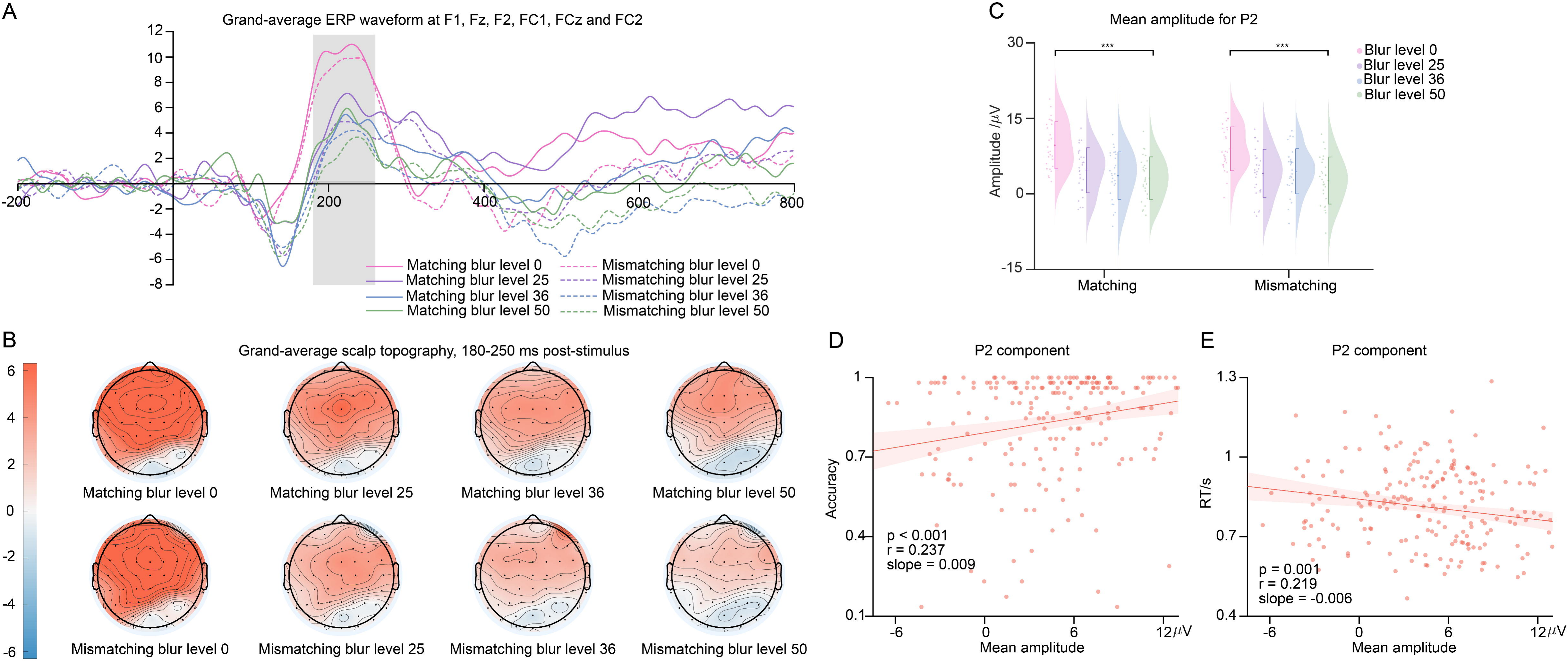
(A) Grand average waveforms of the P2 at Fz, F1, F2, FCz, FC1, and FC2 electrode sites for each condition; the grey shadow area marks the 180–260 ms time window. (B) Grand average topographic maps in the 180–260 ms time window for each condition. (C) Mean amplitudes of the P2 for individuals for each condition (quantified from 180 to 260 ms). (D) and (E) Correlation between mean amplitude of the P2 and accuracy/reaction time, respectively. Each circle represents a single participant.

As shown in Fig. 5, mean N400 amplitude showed significant main effects of blur level (F(3,78) = 11.686, *p* < 0.001, *η_p_*^2^ = 0.310) and semantic congruency (F(1,26) = 43.246, *p* < 0.001, *η_p_*^2^ = 0.625), as well as a significant interaction (F(3,78) = 7.735, *p* < 0.001, *η_p_*^2^ = 0.229). The simple effect of blur level was significant on matching trials (F(3,78) = 12.385, *p* < 0.001, *η_p_*^2^ = 0.608) and nonsignificant on mismatching trials (F(3,78) = 2.383, *p* = 0.094, *η_p_*^2^ = 0.230). On matching trials, all pairwise comparisons between blur levels were significant except 0 versus 25 (*p* = 0.345) and 36 versus 50 (*p* = 0.309). On mismatching trials, only the comparisons of level 25 with levels 36 (*p* = 0.014) and 50 (*p* = 0.035) reached significance. Comparisons of matching and mismatching trials at each blur level showed significant congruency effects at levels 0 (F(1,78) = 74.703, *p* < 0.001, *η_p_*^2^ = 0.742), blur level 25 (F(1,78) = 28.696, *p* < 0.001, *η_p_*^2^ = 0.525) and blur level 36 (F(1,78) = 5.678, *p* = 0.025, *η_p_*^2^ = 0.179). The congruency effect was nonsignificant at level 50 (F(1,78) = 0.627, *p* = 0.436, *η_p_*^2^ = 0.024).

**Fig. 5.**
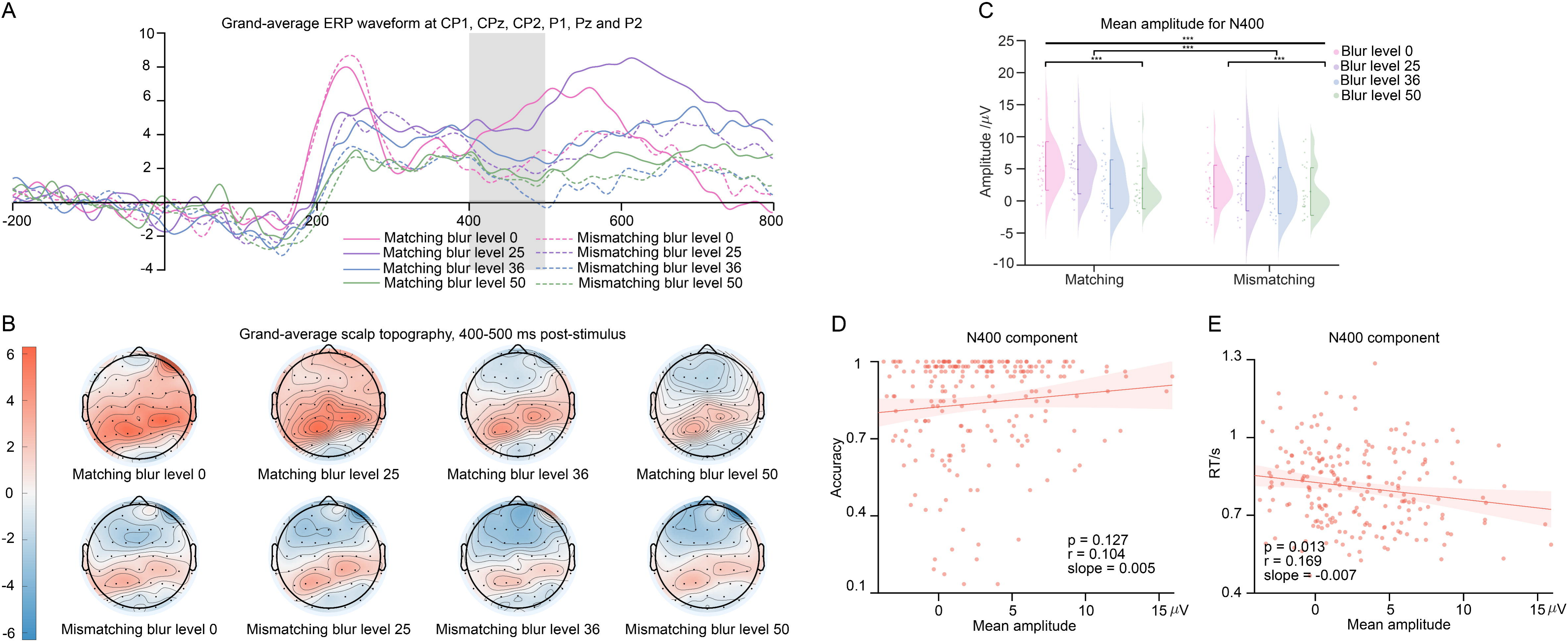
(A) Grand average waveforms of the N400 at CPz, CP1, CP2, Pz, P1, and P2 electrode sites for each condition; the grey shadow area marks the 400–500 ms time window. (B) Grand average topographic maps in the 400–500 ms time window for each condition. (C) Mean amplitudes of the N400 for individuals for each condition (quantified from 400 to 500 ms). (D) and (E) Correlation between mean amplitude of the N400 and accuracy/reaction time, respectively. Each circle represents a single participant.

More positive N400 amplitudes were significantly associated with RTs (r = 0.0.169, *p* = 0.013), but not with accuracy (r = 0.104, *p* = 0.127).

As shown in Fig. 6, mean LPP amplitude showed significant main effects of blur level (F(3,78) = 21.512, *p* < 0.001, *η_p_*^2^ = 0.453) and semantic congruency (F(1,26) = 57.802, *p* < 0.001, *η_p_*^2^ = 0.690), as well as a significant interaction (F(3,78) = 6.417, *p* = 0.001, *η_p_*^2^ = 0.198). The simple effect of blur level was significant on both matching trials (F(3,78) = 21.352, *p* < 0.001, *η_p_*^2^ = 0.727) and mismatching trials (F(3,78) = 8.306, *p* = 0.001, *η_p_*^2^ = 0.509). All pairwise comparisons between blur levels were significant except 36 versus 50 on matching trials (*p* = 0.064) and 0 versus 25 on mismatching trials (*p* = 0.730). The congruency effect was significant at blur levels 0 (F(1,78) = 25.056, *p* < 0.001, *η_p_*^2^ = 0.491), blur level 25 (F(1,78) = 48.658, *p* < 0.001, *η_p_*^2^ =0.652) and blue level 36 (F(1,78) = 29.706, *p* < 0.001, *η_p_*^2^ =0.533). At level 50, the congruency effect was nonsignificant (F(1,78) = 1.578, *p* = 0.220, *η_p_*^2^ = 0.057).

**Fig. 6.**
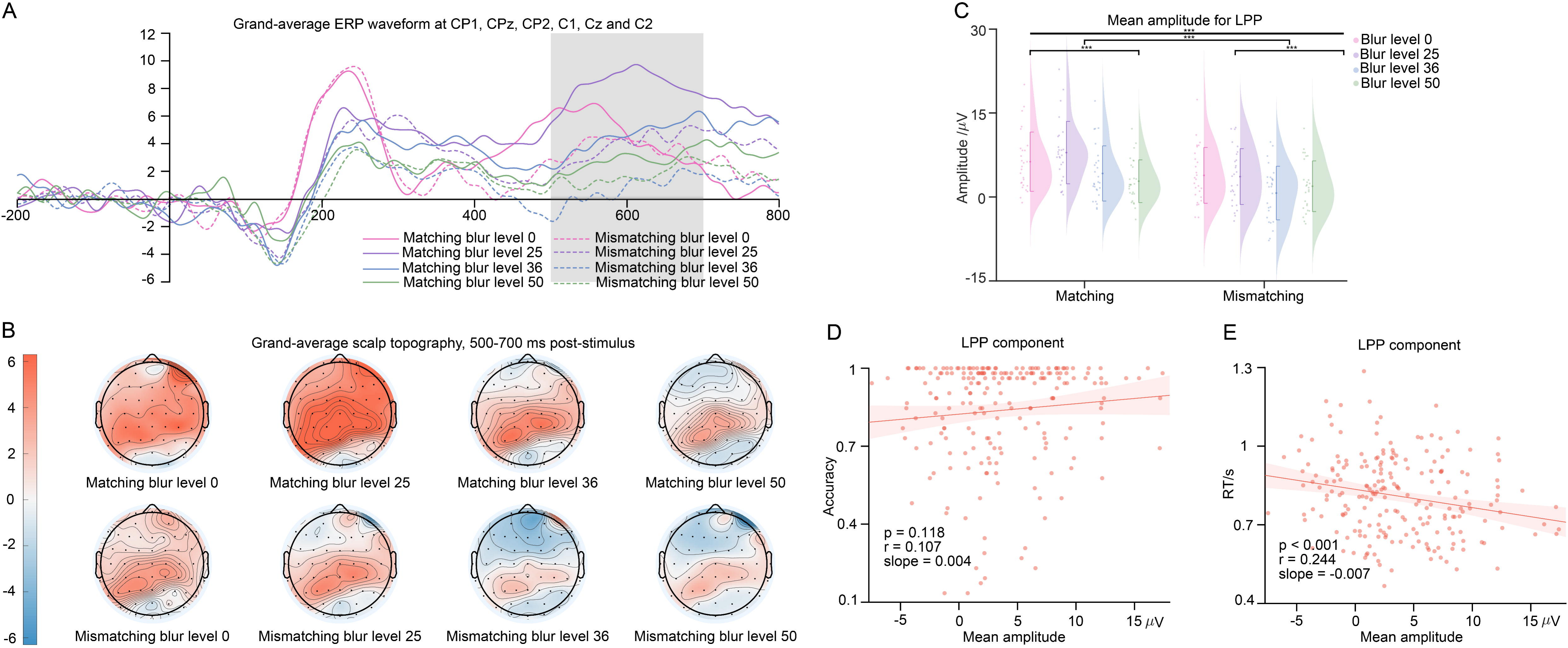
(A) Grand average waveforms of the LPP at CPz, CP1, CP2, Cz, C1, and C2 electrode sites for each condition; the grey shadow area marks the 500–700 ms time window. (B) Grand average topographic maps in this time window for each condition. (C) Mean amplitudes of the LPP for individuals for each condition (quantified from 500 to 700 ms). (D) and (E) Correlation between mean amplitude of the LPP and accuracy/reaction time, respectively. Each circle represents a single participant.

Correlation analysis revealed a significant correlation between RT and LPP amplitude (r = 0.244, *p* < 0.001), but not for accuracy (r = 0.107, *p* = 0.118).

### 3.3 Time-resoled decoding

Figure 7a shows the time-resolved decoding results for distinguishing matching from mismatching trials at each of the four blur levels. The intervals of significantly above-chance decoding (chance = 50%) began progressively later as blur increased, extending from approximately 392 to 800 ms after stimulus onset at blur level 0, from 453 to 800 ms at level 25, and from 616 to 800 ms at level 36. At blur level 50, decoding accuracy did not significantly exceed chance at any point during the poststimulus interval.

**Fig. 7.**
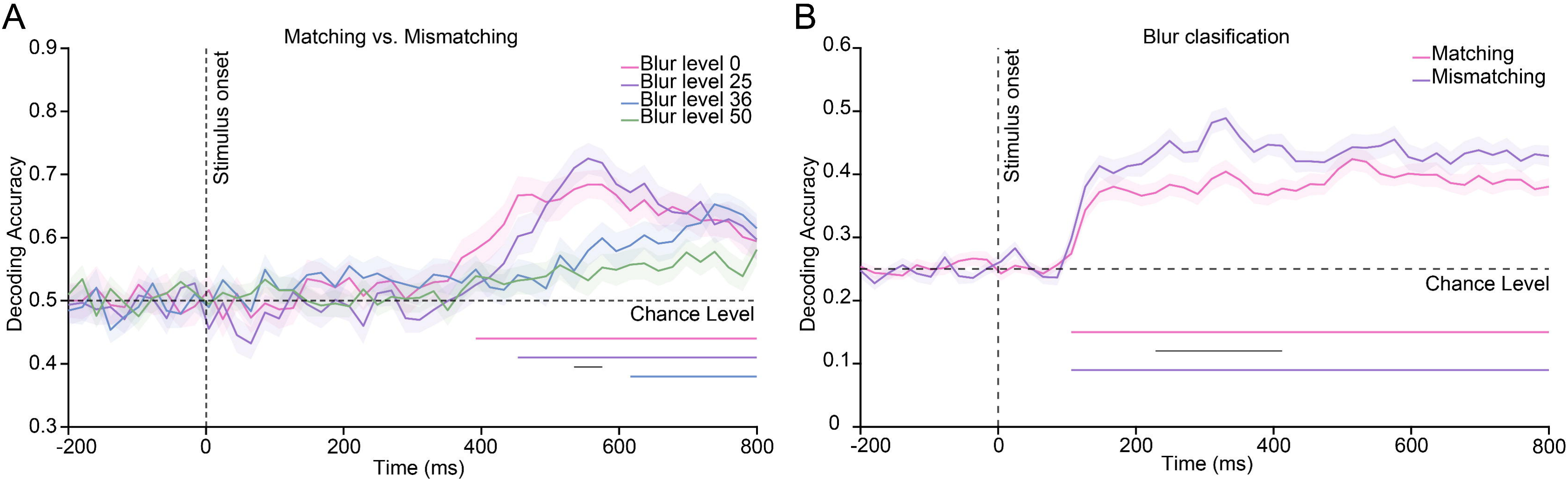
(A) Time-resolved decoding accuracy for distinguishing matching from mismatching trials at each of the four blur levels. (B) Time course of four-class decoding accuracy for distinguishing the four blur levels separately on matching and mismatching trials.

Figure 7b shows the time course of four-class decoding accuracy for distinguishing the four blur levels separately on matching and mismatching trials. In both conditions, decoding accuracy significantly exceeded the 25% chance level from approximately 106 to 800 ms after stimulus onset. Decoding accuracy was higher on mismatching trials than on matching trials from approximately 229 to 412 ms.

Figure 8a shows time-resolved decoding accuracy for pairwise comparisons among the four blur levels (0, 25, 36, and 50) on matching trials. Decoding accuracy significantly exceeded chance (50%) from approximately 127 to 800 ms for both the level 0 vs. level 25 and level 0 vs. level 36 comparisons, and from 106 to 800 ms for the level 0 vs. level 50 comparison. For level 25 versus level 36 blur, two intervals showed significant above-chance decoding (269–351 ms and 412–800 ms). For level 25 versus level 50 blur, decoding accuracy significantly exceeded chance from 229 to 800 ms.

**Fig. 8.**
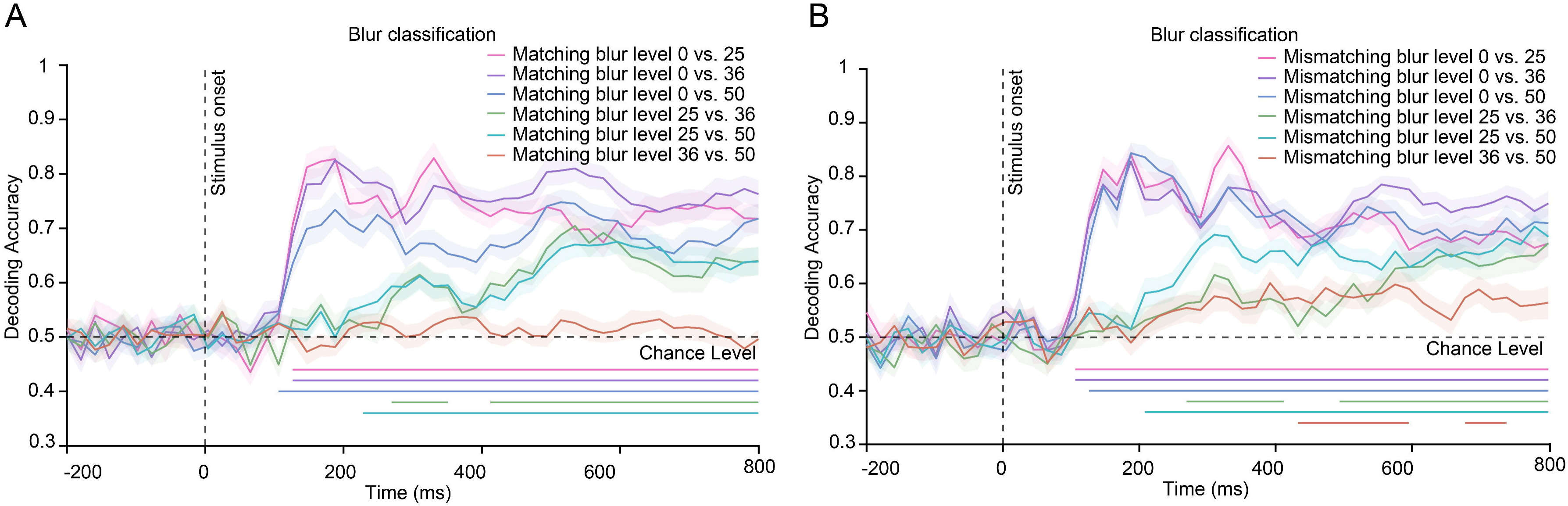
(A) Time-resolved decoding accuracy for pairwise comparisons among the four blur levels (0, 25, 36, and 50) on matching trials. (B) Corresponding results for mismatching trials.

Figure 8b shows the corresponding results for mismatching trials. Decoding accuracy significantly exceeded chance from approximately 106 to 800 ms for both the level 0 vs. level 25 and level 0 vs. level 36 comparisons, and from 127 to 800 ms for the level 0 vs. level 50 comparison. Accuracy was significantly above chance during two intervals for level 25 versus level 36 blur (269–412 ms and 494–800 ms) and during one interval for level 25 versus level 50 blur (208–800 ms). For level 36 versus level 50 blur, significant above-chance decoding occurred during two shorter intervals (433–596 ms and 678–739 ms).

## 4. Discussion

In this study, we used event-related potentials (ERPs) and time-resolved decoding to examine how blurring a written Chinese word affected judgments of whether it matched a spoken word. The behavior results showed that accuracy declined as blur increased, and the effect of congruency on both accuracy and reaction time varied with blur level. The early N170 and P2 amplitudes were sensitive to the written word quality. In the later N400 and LPP windows, visual blur also modulated the difference between matching and mismatching word pairs. Pairwise decoding showed that clear words could be distinguished from words at each of the three blur levels from approximately 106–127 ms, whereas decoding of slight versus moderate blur first exceeded chance at approximately 269 ms in both matching and mismatching trials. Congruency decoding emerged later: the first above-chance intervals began at approximately 392, 453, and 616 ms for clear, slightly blurred, and moderately blurred words, respectively. Under severe blur, congruency decoding did not exceed chance within the 800-ms epoch. These findings are consistent with the bimodal interactive activation model (BIAM) of word recognition (Grainger & Holcomb, 2009) and suggest that print quality shapes both the early processing of a written word and its subsequent comparison with a spoken word.

For behavioral data, we computed inverse efficiency scores (IES) to index overall processing efficiency. At blur levels 0 and 25, IES in the matching condition were smaller than in the mismatching condition, revealing an audio-visual consistency facilitation effect (Anderson & Holcomb, 1995; Ludwig et al., 2011). Under severe blur, this pattern reversed into a processing disadvantage for matching trials, consistent with evidence that degraded visual input renders the visual representation unreliable for cross-modal verification (Alsius et al., 2018; MacDonald et al., 2000).

Additionally, we used signal detection theory to distinguish changes in sensitivity from changes in response criterion (Baart et al., 2017). Discriminability (d′) declined with each increase in blur, and all six pairwise differences were significant (see Supplementary Materials, Section 2). Within the BIAM framework, this graded decline is consistent with the loss of orthographic information needed to identify the written word. The response criterion (c) differed significantly between level 50 and each of the three lower levels, with no significant differences among levels 0, 25, and 36. Together with the accuracy advantage for mismatching pairs at level 50, this shift suggests that participants were more inclined to respond “mismatch” under severe blur. Such a shift favors correct responses on mismatching trials at the cost of more errors on matching trials.

Print quality affected both the posterior N170 and the frontocentral P2 components. Clear words elicited a more negative N170 and a more positive P2 than blurred words. Neither component showed a significant congruency effect. The N170 result accords with provues evidence that this response is sensitive to the visual form of print (Amora et al., 2022; Bentin et al., 1999; Civera et al., 2024). For the two-character words used here, blurring the strokes reduced the visual detail available to distinguish one character from another. In BIAM terms, this manipulation affects the input to orthographic processing. Semantic relatedness can also modulate P2 amplitude when readers judge pairs of written Chinese words (Yang et al., 2026). In the present audiovisual task, the P2 effect was associated with the legibility of the written word. P2 amplitude also covaried with accuracy and reaction time in analyses pooled across participants and conditions. These associations leave open how much of the relationship arose from differences in difficulty across blur levels.

Four-way classification of blur level exceeded the 25% chance level from approximately 106 to 800 ms on both matching and mismatching trials. Pairwise decoding showed that clear words could be distinguished from words at each of the three blur levels from approximately 106–127 ms, whereas decoding of slight versus moderate blur first exceeded chance at approximately 269 ms in both matching and mismatching trials. Four-way accuracy was also higher for mismatches than for matches between approximately 229 and 412 ms. Thus, even among blurred words that elicited similar mean N170 and P2 amplitudes, the scalp patterns retained information about the degree of blur. A similar ordering emerged in a Chinese color-word Stroop task, where EEG patterns distinguished intact from incomplete characters earlier than they distinguished congruent from incongruent word–color pairings (G. Zhang et al., 2025). Low-level image properties can support EEG classification (Lützow Holm et al., 2024). Our blur classifier could therefore distinguish differences in the appearance of the characters even when their identity was uncertain.

In the later N400 and LPP windows, visual blur also modulated the difference between matching and mismatching word pairs. The N400 (400–500 ms) distinguished the two conditions at clear, slight, and moderate blur levels. The congruency effect was nonsignificant under severe blur. The N400 is sensitive both to semantic relatedness across spoken and written words (Holcomb & Anderson, 1993) and to whether a Chinese character is paired with its corresponding speech sound (Ju et al., 2024). In a visual lexical decision task with Chinese characters, semantic priming produced a larger N400 difference for slightly degraded targets than for highly degraded targets (Xiong et al., 2024). Blur had a significant overall effect on N400 amplitude on matching trials, where both inputs could activate the same meaning, and a nonsignificant overall effect on mismatching trials. This pattern fits the BIAM account that degrading print reduces the contribution of the written word to shared semantic activation. The spoken word can still activate its own meaning even when the written word is difficult to identify.

Congruency effects extended into the LPP window (500–700 ms) for clear, slightly blurred, and moderately blurred words. LPP amplitude also covaried with reaction time. In this task, readers had to use the information supplied by the two words to choose a response. In a study that required explicit judgments of semantic relatedness between two written words, the relationship between the words also modulated a late positive complex (Mech et al., 2022). Given the sensitivity of the LPP to task-relevant information (Hajcak & Foti, 2020), continued evaluation of the pair during that decision could contribute to the late positivity. The BIAM specifies how the two word forms can activate a common meaning, but it leaves open how readers use that activation to make an explicit matching judgment.

The time course of congruency decoding helps qualify this interpretation. Above-chance intervals for matching versus mismatching trials began at approximately 392, 453, and 616 ms for clear, slightly blurred, and moderately blurred words, respectively, and extended to 800 ms. Under severe blur, we found no significant above-chance interval. At moderate blur, the N400 contrast was already significant in the 400–500 ms window, even though the first above-chance decoding interval began around 616 ms. This difference illustrates how ERP averages and multivariate patterns can reveal complementary aspects of the neural response to words (Wang & Kuperberg, 2024). The later cluster boundaries are consistent with slower access to the written word, but weaker or more variable activation could also yield later detection. The start of a significant cluster can fall later than the underlying effect onset (Rousselet, 2025), and our cluster tests did not directly compare latencies across blur levels. Because the EEG analyses included only correct responses, lower accuracy under severe blur may also have reduced sensitivity in that condition.

Several limitations warrant note. First, the matching task leaves open how much phonology and meaning each contributed to the congruency effect. Comparing spoken–written word pairs that share a pronunciation but differ in meaning (homophones) with pairs that share a meaning but differ in pronunciation (synonyms) would help distinguish these contributions within the BIAM. Second, response preparation may have contributed to the late EEG difference between matches and mismatches. Although key mappings were counterbalanced across participants, each participant used a fixed hand for each judgment. Varying the mapping across trials and revealing it only after the EEG interval would separate congruency from preparation of a specific hand movement (Sandhaeger et al., 2023). Third, the ERP–behavior correlations pooled repeated observations across participants and conditions. A multilevel analysis could test whether ERP amplitude covaries with performance within individuals after accounting for blur and congruency (Bakdash & Marusich, 2017). Finally, the four blur levels leave the decline in congruency decoding between blur 36 and blur 50 unresolved. Sampling intermediate blur levels would help determine whether decoding accuracy declines gradually or sharply over this range. Equalizing the number of correct trials averaged into each pseudotrial would also help control for differences in signal-to-noise ratio across conditions.

## CRediT authorship contribution statement

**Ying Xin**: Data Curation, Writing – review & editing, Writing – original draft, Visualization, Validation, Software, Resources, Methodology, Investigation; **Qiyao An**: Writing – review & editing, Writing – original draft, Methodology; **Fengyu Cong**: Writing – review & editing, Writing – original draft, Visualization; **Wenbo Luo**: Writing – review & editing, Writing – original draft, Visualization, Validation, Supervision; **Guanghui Zhang**: Writing – review & editing, Writing – original draft, Visualization, Validation, Supervision, Software, Resources, Methodology, Conceptualization;

## Funding information

This study was funded by Liaoning Normal University High-level Scientific Research Achievements Cultivation Project (No. 25GDL004), and the Natural Science Foundation of Liaoning Province (No. 2025-BS-0780).

## Declaration of competing interest

None.

## Data availability

The data and analysis scripts are available from the corresponding author upon reasonable request.

## Acknowledgments

We gratefully acknowledge the assistance of Xinran Wang in data collection, and thank all participants for their time, effort, and cooperation during the experiment.

## Notes

### Competing Interest Statement

The authors have declared no competing interest.

