## Supplementary Materials for "Visual degradation shapes the temporal dynamics of audiovisual word matching: An ERP and decoding study"

**1. Behavior pilot experiment**

Before the main EEG experiment, we conducted a behavioral pilot experiment to determine which blur levels (i.e., clear, slight, moderate, severe) to use especially for the slightly and moderately blurred word images.

**1.1 Participants**

We recruited 30 healthy undergraduate students at Liaoning Normal University (15 men; age range: 19–27 years, mean age: 24 ± 2.44 years). All participants were right‑handed and reported normal hearing alongside normal or corrected‑to‑normal visual acuity, with no documented neurological or psychiatric conditions. Participants for the formal EEG experiment were recruited independently, and the two samples were non-overlapping. Each participant provided written informed consent before commencing the experiment. The protocol was approved by the Institutional Review Board of Liaoning Normal University (No.: LL2026387), and all procedures complied with the Declaration of Helsinki.

**1.2 Material**

Forty semantics of object were selected, and all processing steps of visual and auditory materials followed the standard EEG experiment, see the material section for details.

Before conducting the behavioral experiment, we used unblurred word images as a baseline for evaluating blur. Images blurred with a Gaussian standard deviation (σ) below 10 were nearly indistinguishable from the unblurred images. At σ = 50, words were hard to identify, so we selected this value as the maximum blur level for the main EEG experiment. In the pilot experiment, we tested 12 blur levels (i.e., 10, 20, 25, 30, 32, 34, 36, 38, 40, 42, 44, 46) ranging from σ = 10 to σ = 46 using the same trial procedure as in the main EEG experiment to determine the slight and moderate blurred levels

**1.3 Data analysis**

To identify candidate blur levels for the main EEG experiment, we used paired t test compare all 66 pairs of Gaussian blur levels (σ =10, 20, 25, 30, 32, 34, 36, 38, 40, 42, 44, 46). We analyzed behavioral accuracy (ACC) and reaction time (RT) separately within each condition (matching and mismatching). We adjusted all p values for multiple comparisons using a false discovery rate (FDR) correction. In the heatmaps, one, two, and three asterisks indicate FDR-adjusted p values below 0.05, 0.01, and 0.001 levels, respectively. The label "ns" indicates an adjusted p values of 0.05 or greater.

**1.4 Result**

For reaction time (see Fig. 1B), pairwise t-test results showed that comparisons among the lower blur levels (10 - 34) were all non-significant (ns). Non-significant (ns) differences were mainly concentrated among adjacent higher blur levels (e.g., 36–40 and 42–44), and the comparison between 44 and 46 was also non-significant (ns). The remaining pairwise comparisons reached significance.

Figure 1 summarizes pairwise comparisons among blur levels in the behavioral pilot experiment, with matching and mismatching trials considered together. For behavioral accuracy (see Fig. 1A), all comparisons among the three lowest blur levels (σ = 10, 20, and 25) were nonsignificant. Each of these three levels differed significantly from every higher level tested (σ = 30–46, all FDR-adjusted p values < .001). Among the higher levels, all pairwise differences were significant except for the comparison between σ = 30 and σ = 32.

For reaction time (Fig. 1B), all pairwise differences among blur levels from σ = 10 to σ = 34 were significant. Among the higher blur levels (σ = 36–46), none of the adjacent pairs differed significantly in reaction time after FDR correction (e.g., 36 vs. 38). The remaining pairwise comparisons almost reached significance.

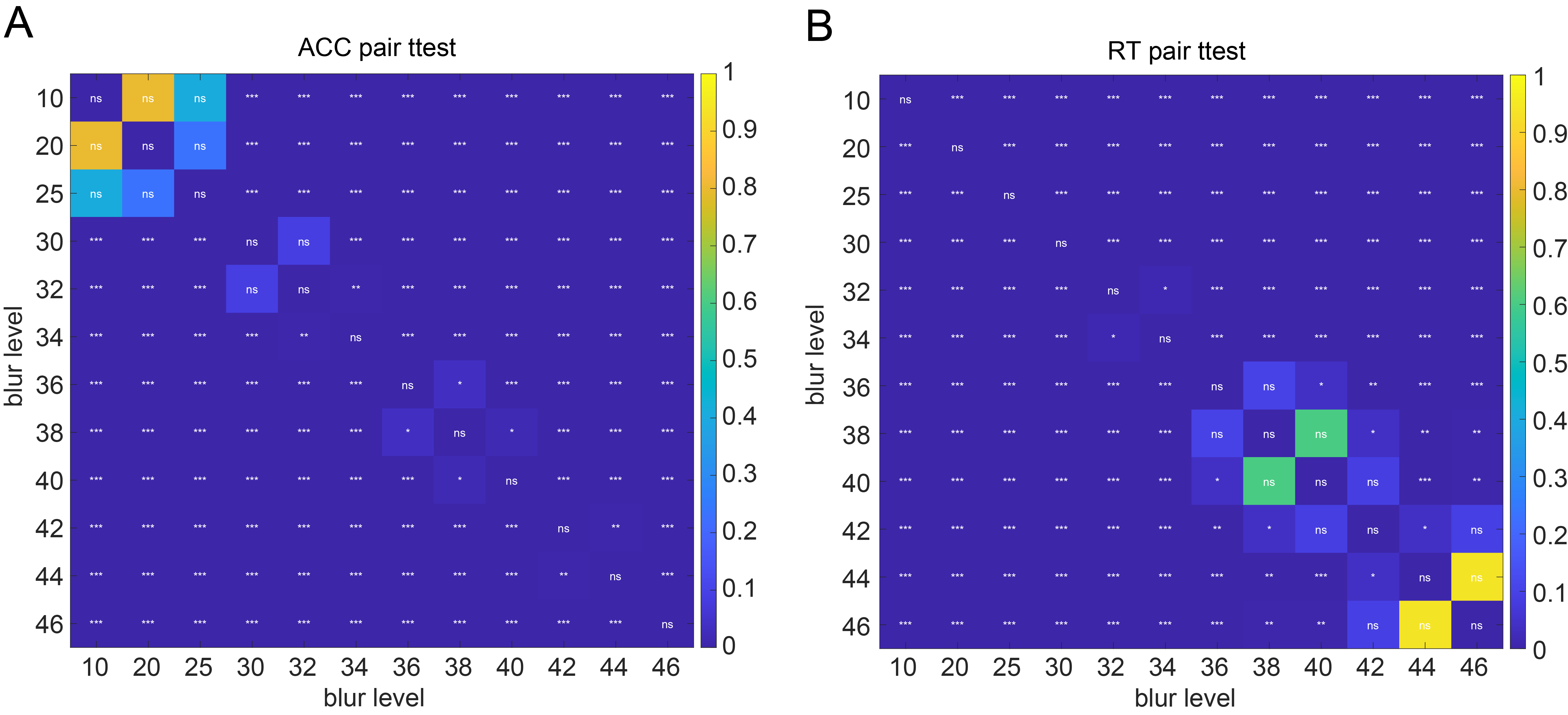

**Fig. 1.** Heatmaps of paired‑samples *t*‑tests across Gaussian blur levels in the behavioral pilot experiment (collapsed over matching and mismatching trials). (A) Heatmap for behavioral accuracy (ACC) pairwise *t*‑tests. (B) Heatmap for reaction time (RT) pairwise *t*‑tests. Both axes denote Gaussian blur σ levels. The color bar encodes test statistics. “ns” indicates non‑significant comparisons (FDR‑adjusted *p* ≥ 0.05).

For matching accuracy (see Fig. 2A), pairwise t-test results across blur levels showed that comparisons within the lower blur levels (10, 20, 25) were mostly non-significant (ns), whereas these levels differed significantly from higher blur levels (30–46, p < 0.001). All remaining pairwise comparisons were significant.

For mismatching accuracy (see Fig. 2B), pairwise t-test results showed that comparisons among the lower blur levels (10, 20, 25) were mostly non-significant (ns). Non-significant (ns) differences were mainly concentrated among adjacent higher blur levels (30 - 34, 36 - 46), whereas the remaining pairwise comparisons reached significance.

For matching reaction time (see Fig. 2C), pairwise t-test results showed that comparisons among the lower blur levels (10 - 34) were all significant. Non-significant (ns) differences were mainly concentrated among adjacent higher blur levels (36–40 and 44 - 46). The remaining pairwise comparisons reached significance.

For mismatching reaction time (see Fig. 2D), pairwise t-test results showed that comparisons among the lower blur levels (10–34) were all significant, whereas non-significant (ns) differences were mainly concentrated among the higher blur levels (36–46).

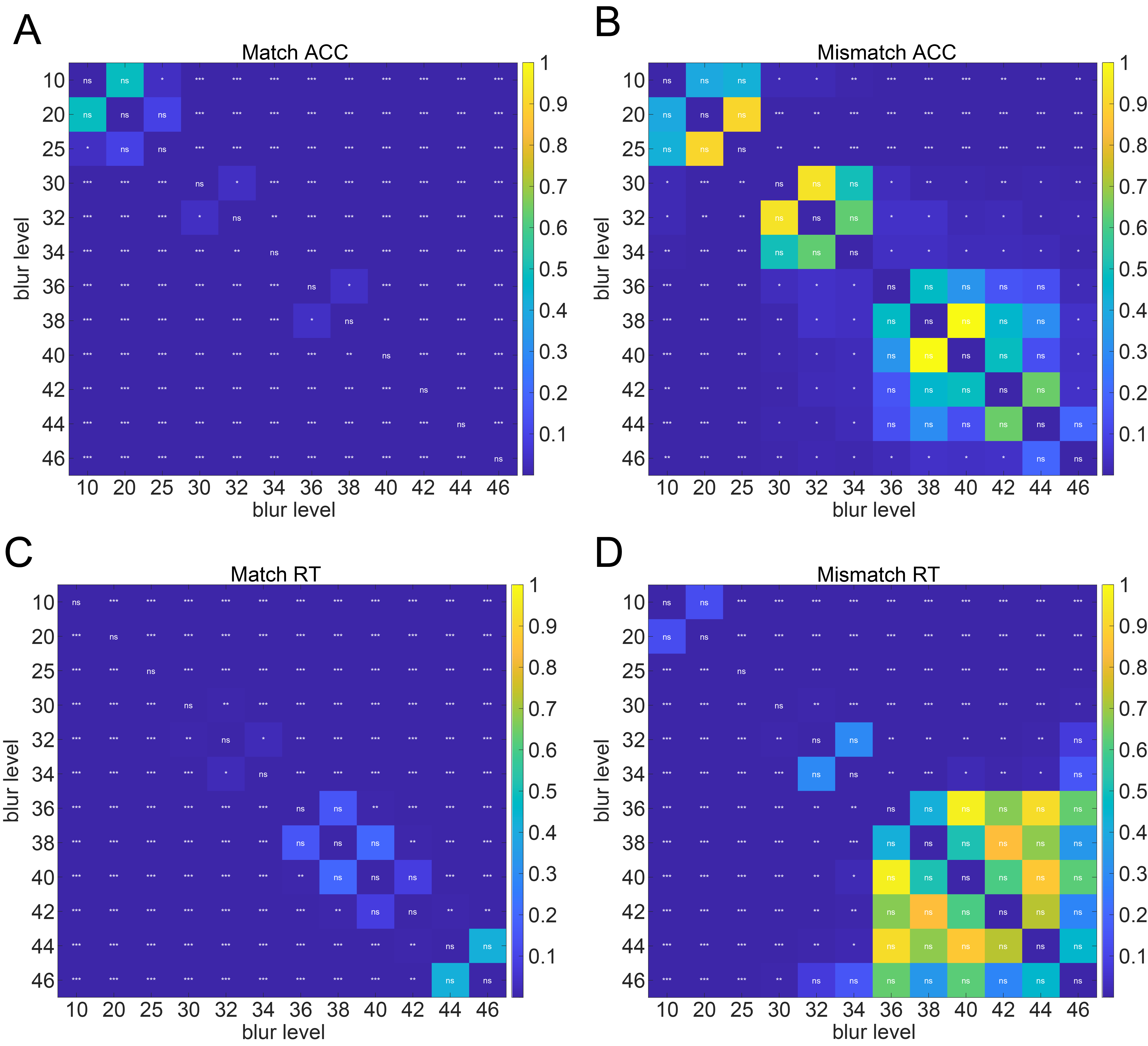

**Fig. 2.** Heatmaps of paired‑samples *t*‑tests separated for matching and mismatching trials. (A) Accuracy for matching trials (Match ACC). (B) Accuracy for mismatching trials (Mismatch ACC). (C) Reaction time for matching trials (Match RT). (D) Reaction time for mismatching trials (Mismatch RT). Horizontal and vertical axes represent Gaussian blur σ levels. “ns” stands for non‑significant differences after FDR correction; asterisks indicate corresponding significance levels.

Combined with the above results, the main EEG experiment thus included four levels of visual word blur. The two levels selected in the pilot experiment (σ = 25 and 36) served as the slight and moderate blur conditions, respectively. Unblurred words (σ = 0) served as the baseline, and σ = 50 served as the severe blur condition because preliminary inspection indicated that words were difficult to identify at this level.

**2. Signal detection analysis**

we used signal detection theory to distinguish participants’ ability to discriminate matching from mismatching spoken–written word pairs (d′) from their tendency to favor one response over the other (c) (Baart et al., 2017). We calculated both measures from behavioral accuracy separately for each participant at each visual blur level (0, 25, 36, and 50).

We treated matching pairs as signal-present trials. A “match” response was scored as a hit on a matching trial and as a false alarm on a mismatching trial. Thus, the hit rate (H) was the proportion of correct responses on matching trials, and the false-alarm rate (FA) was one minus the proportion of correct responses on mismatching trials. We calculated discriminability and response criterion as follows:

$$\begin{aligned} d^{'}=z\left( H \right)-z\left( FA \right) \#\left( 1 \right) \end{aligned}$$

$$\begin{aligned} c=\left( z\left( H \right)+z\left( FA \right) \right)/2 \#\left( 2 \right) \end{aligned}$$

Here, *z* denotes the inverse of the standard normal cumulative distribution function. Higher d′ values indicate better discrimination between matching and mismatching pairs. With “match” coded as the signal-present response, positive c values indicate a bias toward responding “mismatch,” negative values indicate a bias toward responding “match,” and zero indicates a neutral criterion.

We analyzed *d′* and *c* in separate one-way repeated-measures ANOVAs with blur level as the within-participant factor. We applied the Bonferroni correction to the six pairwise comparisons for each measure.

**2.1 Result**

For discriminability, blur levels significanly affected d′ (F(3,78) = 393.948, *p* < 0.001, ${\text{η}_{\text{p}}}^{\text{2}}$ = 0.938). Discriminability declined with each increase in blur, and all six pairwise comparisons were significant. Relative to level 0, d′ was lower at level 25 (mean difference = 0.493, SE = 0.120, p = 0.002), level 36 (mean difference = 2.208, SE = 0.113, p < 0.001), and level 50 (mean difference = 3.269, SE = 0.125, p < 0.001). Discriminability was also higher at level 25 than at levels 36 and 50 (mean differences = 1.715 and 2.776, SEs = 0.088 and 0.110, respectively, both ps < 0.001). Finally, d′ was higher at level 36 than at level 50 (mean difference = 1.06, SE = 0.086, p < 0.001).

For response criterion (c), blur level also significantly affected *c* (F(3,78) = 14.913, *p* < 0.001, ${\text{η}_{\text{p}}}^{\text{2}}$ = 0.365). The criterion was higher at level 50 than at level 0 (mean difference = 0.508, SE = 0.117, p = 0.001), level 25 (mean difference = 0.481, SE = 0.118, p = 0.002), and level 36 (mean difference = 0.402, SE = 0.078, p < 0.001). The three lower blur levels did not differ significantly from one another (all adjusted ps > 0.05). Thus, participants were more inclined to respond “mismatch” under severe blur than at any of the three lower blur levels.

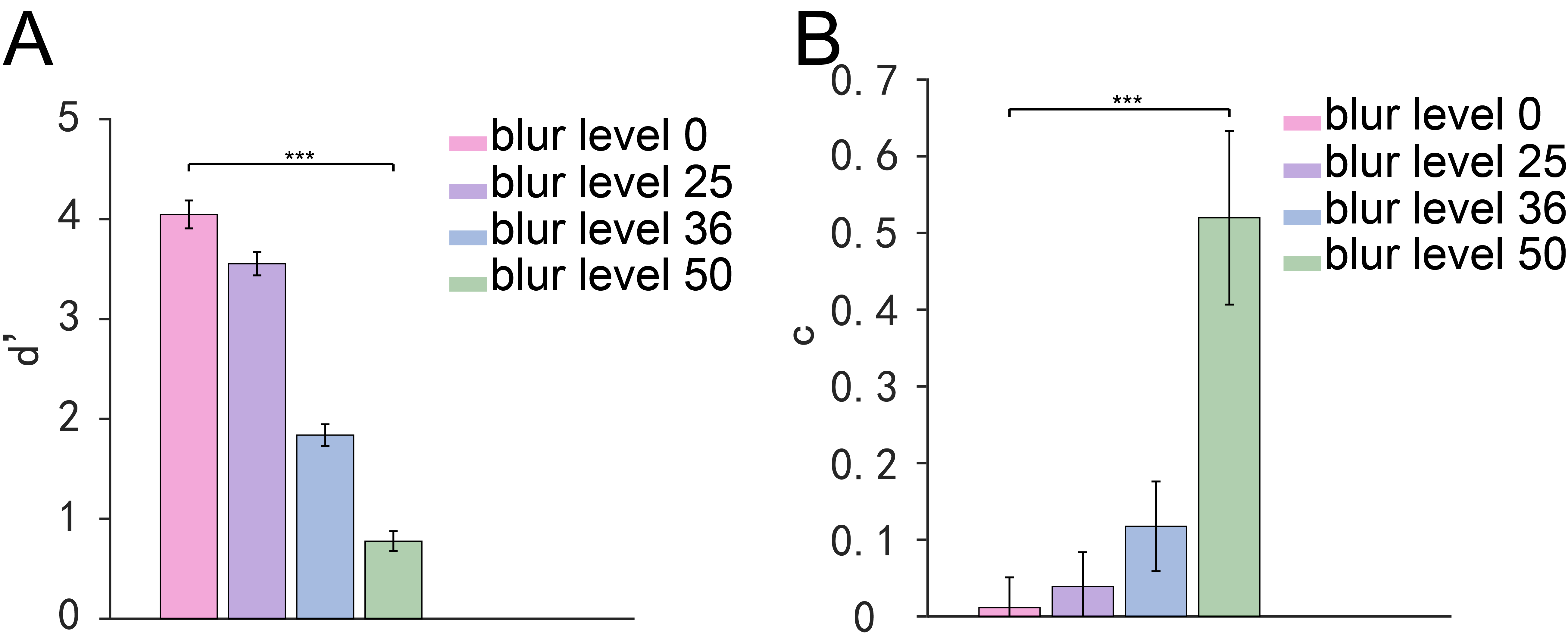

**Figure 4.** Signal‑detection‑theory measures (discriminability *d*′ and response criterion *c*) as a function of visual‑word blur level. (A) Discriminability index *d*′. Higher *d*′ reflects better ability to discriminate matching from mismatching spoken‑written word pairs. (B) Response criterion *c*. Positive *c* values indicate a response bias toward reporting “mismatch”; negative values indicate bias toward reporting “match”.
